# Transcranial magnetic stimulation evokes a late response after the motor-evoked potential in relaxed hand muscle

**DOI:** 10.64898/2026.12.06.770775

**Authors:** Ke Ma, Siwei Liu, Charalambous C. Charalambous, Sabrina Lorenz, Lukas Hadinger, Lisa-Maria Scherleitner, Thomas Kammer, Stephan M. Goetz

## Abstract

**Background:** In contracting muscle, the motor-evoked potential (MEP) elicited by transcranial magnetic stimulation (TMS) is followed by an electromyographic (EMG) silent period that often ends with continuous EMG bursts. Relaxed muscle, however, was considered to only display one directly evoked MEP.

**Objective:** We observed a late EMG response after the TMS-evoked MEP in the relaxed first dorsal interosseous (FDI) muscle and aimed to characterise this response.

**Methods:** We analysed 3,973 single-pulse TMS trials from the relaxed FDI of 22 healthy right-handed adults. After a relaxation screen, an automated detector identified the MEP as well as a late response that appeared like an echo, and each echo detection was inspected visually. Mixed-effects models related the occurrence, onset latency and amplitude of the echo to stimulation strength, MEP amplitude and pre-stimulus EMG.

**Results:** An echo followed the MEP in 435 of 1,845 trials with an MEP (23.6%) and in 21 of 22 subjects. Its median onset latency was 218.8 ms and its median amplitude 48.9 µV. The echo rate was an inverted-U function of stimulation strength with a peak near 49 %MSO, and the fitted onset latency increased with strength from 171 ms to 335 ms. The echo amplitude increased with MEP amplitude and pre-stimulus EMG, whereas pre-stimulus EMG was not significantly associated with echo occurrence.

**Conclusions:** Such MEP echos turn out to be frequent, irregular late responses of relaxed hand muscles. Its strength-dependent latency resembles the end of the cortical silent period, a resemblance consistent with a release from post-stimulus inhibition.

## 1. Introduction

Transcranial magnetic stimulation (TMS) can activate intracortical circuits in the primary motor cortex [1, 2] and, at sufficient stimulation strength, corticospinal axons directly [2]. In surface electromyography (EMG), a supra-threshold pulse evokes a motor-evoked potential (MEP) in the target muscle [3]. During a voluntary muscle contraction, the TMS pulse not only evokes an MEP but also interrupts the ongoing EMG activity. This pause, the cortical silent period, lasts approximately 50–300 ms and lengthens with stimulation strength [4–9]. When the silent period ends, the EMG often returns with a brief burst above the pre-stimulus baseline. In the voluntarily contracted first dorsal interosseous (FDI) muscle, the amplitude of this burst increased with stimulation strength and with the duration of the silent period [10].

In relaxed muscle, the baseline EMG carries no ongoing activity, so no silent period can be observed after the MEP. Nevertheless, earlier studies reported late EMG responses in relaxed muscles after transcranial stimulation. Holmgren et al. [11] recorded from two forearm muscles (the flexor and extensor carpi radialis) and two leg muscles (the tibialis anterior and the triceps surae) and observed, in relaxed muscle, a response with a latency above 150 ms. Because this latency increased with stimulation strength, the authors suggested that the response may mark the end of post-stimulus inhibition. Late responses also occurred in the relaxed quadriceps, hamstrings, tibialis anterior and triceps surae [12] and in the relaxed biceps of children [13].

Surprisingly, we observed a late EMG response after the MEP in the relaxed FDI muscle; we call this response the MEP echo (Fig. 1A). The observation is of interest because the muscle was relaxed, so there was no voluntary contraction for the pulse to interrupt. To our knowledge, no previous study has systematically characterised this response in an intrinsic hand muscle, the standard target of TMS. How the MEP echo depends on stimulation strength, MEP amplitude and pre-stimulus EMG remains unknown. In this study, we analyse the MEP echo across 3,973 trials from 22 subjects and report how often it occurs and how its occurrence, onset latency, amplitude and waveform relate to these three variables.

**Figure 1.**
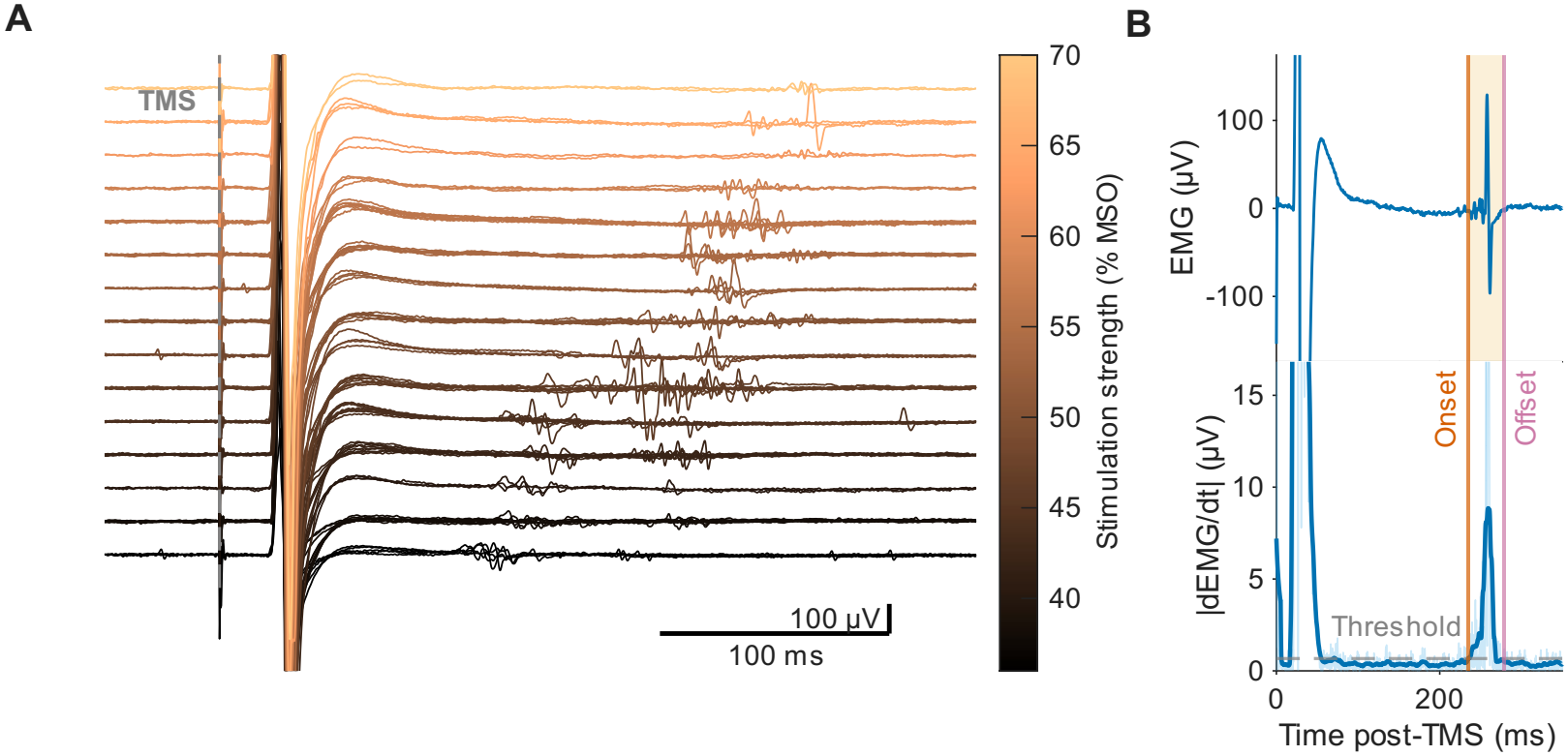
MEP echo in the relaxed first dorsal interosseous muscle. (A) The 84 echo trials of subject 003 at 15 stimulation strengths (36–70 %MSO), from 50 ms before to 330 ms after the pulse (dashed line), grouped and coloured by strength; the two echo trials at 30 and 32 %MSO are not shown. The scale bars show 100 ms and 100 µV. (B) One trial of the same subject at 65 %MSO, with a biphasic echo of 225 µV. The upper plot shows the low-pass filtered EMG with the detected echo window shaded, and the lower plot its absolute derivative (light) with a 10 ms moving-average envelope (dark) and the detection threshold (dashed).

## 2. Material and methods

### 2.1. Participants

Twenty-four healthy volunteers completed the protocol and received financial compensation. The present analysis includes the 22 right-handed subjects (10 male; age 22.5 *±*1.7 years, range 19–27 years). All participants gave written informed consent. The study followed the Declaration of Helsinki and was approved by the Ethics Committee of the University of Ulm (331/22).

### 2.2. Transcranial magnetic stimulation and EMG recording

A MagPro X100 stimulator (MagVenture, Farum, Denmark) delivered biphasic pulses through a figure-of-eight coil (MC-B70) over the motor hot spot of the left hemisphere, with the coil flat on the scalp (0° tilt). Neuronavigation (PowerMAG View, neurocare, Ilmenau, Germany) monitored the coil position throughout each session. The EMG of the relaxed right FDI was recorded with a belly–tendon montage, band-pass filtered between 10 Hz and 2 kHz and digitised with a sampling interval of 200.4 µs (4.99 kHz). Each trial consisted of two contiguous blocks of 4,096 samples (approximately 821 ms each), the pre-stimulus block and the post-stimulus block.

Each session comprised 11 to 13 stimulation strengths with 10 pulses at each strength (110–130 pulses; three sessions had one additional pulse). The strengths covered 5–70% of the maximum stimulator output (MSO), from below the motor threshold to the strength of the maximum response. The pulses were delivered in randomised order with jittered inter-stimulus intervals of 5–7 s. Each subject contributed one or two sessions, for a total of 3,973 trials (Appendix D). During the recording, the experimenters monitored muscle relaxation visually and acoustically.

### 2.3. Relaxation screening and pre-stimulus EMG

We verified relaxation offline on the raw EMG with a 10 ms moving root mean square (RMS) [14]. A trial was accepted only if, in the last 100 ms before the pulse, the moving RMS stayed at or below 10 µV, a common rejection threshold for background EMG [15]. The screen accepted 2,468 trials. Two further descriptors characterised the pre-stimulus EMG, namely its RMS (BgRMS) and its peak-to-peak amplitude (BgVpp) in the same window.

### 2.4. Detection of the MEP and the MEP echo

After relaxation screening, each block was low-pass filtered for MEP and echo detection (fourth-order zero-phase Butterworth filter, 600 Hz cut-off), and the first 2 ms of the post-stimulus block were set to zero to suppress the stimulus artefact.

The MEP detector operates on the 10 ms moving standard deviation of the filtered EMG, an envelope that removes any constant (DC) offset but retains amplitude fluctuations. It searches for the MEP onset between 10 ms and 80 ms after the TMS pulse and then identifies the MEP offset after the envelope peak. Because the echo consists of brief undulant components, the echo detector computes the absolute first derivative of the filtered EMG, which emphasises rapid transients, and smooths it with a 10 ms moving average to form the detection envelope. The rectified derivative is also used for the automated detection of the silent period [16]. The echo search runs from the MEP offset to 500 ms after the pulse; trials without an MEP are examined in Appendix B.

For both detectors, the threshold is the 99th percentile of the corresponding pre-stimulus envelope of the same trial, similar to the rules used to detect the silent period [17]. A percentile threshold does not assume a normal distribution, which amplitude measures of the background EMG, such as its peak-to-peak amplitude, do not follow [18]. An onset requires all envelope values in a 10 ms window to stay above the threshold. The end is the point from which on it remains below the threshold. The MEP and echo amplitudes were measured peak to peak, and the echo onset latency was measured from the pulse. Appendix A gives the full equations of both detectors.

### 2.5. Verification of the echo detections and trial sets

Two rules acted on the echo detections. (a) Each detection was displayed with its filtered trace, envelopes and thresholds and inspected visually. This inspection, which was not blinded to stimulation strength, rejected false positives and retained 438 detections. (b) Amplitude outliers were removed with the MATLAB function `isoutlier` and its default median rule [19], under which a detection was an outlier if its log_10_ amplitude lay more than three scaled median absolute deviations from the median. The resulting thresholds were 4.96 µV and 494.74 µV. A rejected detection counted as a trial without an echo, so the trial remained in every denominator. Table 1 defines the trial sets.

**Table 1:**
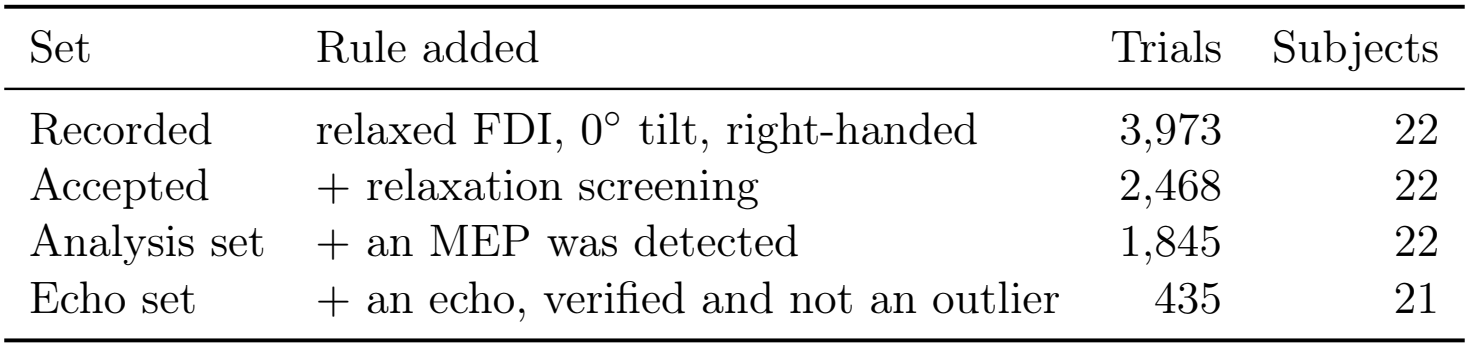
Trial sets. Each row adds one rule to the row above.

| Set | Rule added | Trials | Subjects |
|---|---|---|---|
| Recorded | relaxed FDI, 0° tilt, right-handed | 3,973 | 22 |
| Accepted | + relaxation screening | 2,468 | 22 |
| Analysis set | + an MEP was detected | 1,845 | 22 |
| Echo set | + an echo, verified and not an outlier | 435 | 21 |

### 2.6. Waveform shape analysis

A principal component analysis (PCA) compared the waveform shapes of the MEP and the echo [20]. The MEPs of the analysis set and the echoes of the echo set were analysed separately, each aligned on its own detected onset. Each segment of the raw post-stimulus EMG started 2 ms before the onset and ended when the median aligned power profile reached 99% of its cumulative energy above the pre-onset level. This rule gave 16.2 ms for the MEP and 27.5 ms for the echo. Each segment was demeaned and scaled to unit norm, so that the PCA compared shapes rather than amplitudes. As a direct measure of a common waveform, we also computed the share of the total energy of the normalised segments that is held by their mean.

### 2.7. Statistical analysis

All models were mixed-effects models of trial *i* of subject *j* with the linear predictor

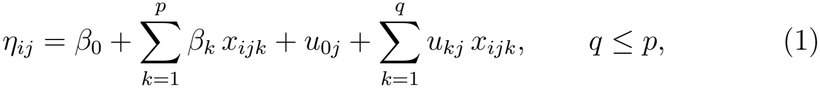

where *x_ijk_* is predictor *k, β_k_* its fixed effect, *u*_0*j*_ the random intercept of subject *j*, and *u_kj_* the random slope of subject *j* for predictor *k*. The random effects *u*_0*j*_, …, *u_qj_* of each subject follow a multivariate normal distribution with zero mean and a full covariance matrix.

The occurrence of an echo (*y_ij_* = 1 with an echo, 0 without) was modelled with binomial generalised linear mixed-effects models (GLMMs) on the analysis set, fitted by the Laplace approximation [21]:

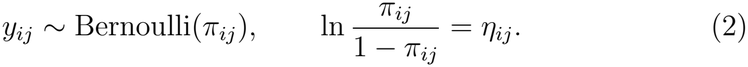

The strength GLMM has *p* = 2, *q* = 1, *x_ij1_* = *S_ij_* and *x_ij2_* = 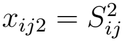, where *S_ij_* = (*P_ij_* − 40 %MSO)*/*(10 %MSO) scales the stimulation strength *P_ij_*. Likelihood-ratio tests compared it with a model without the fixed strength terms but with the random slope, and with a model without the term in 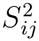. Each strength model was fitted with two optimisers, and the fit with the higher likelihood was kept. Two further GLMMs tested BgRMS and BgVpp, each with *p* = 1, *q* = 0 and the descriptor as *x_ij1_*.

The onset latency and the echo amplitude, *Y_ij_*, were modelled with linear mixed-effects models (LMEs) on the echo set [22]:

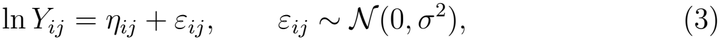

with *p* = *q* = 2, *x_ij1_* = *w_ij_* and *x_ij2_* = *B_ij_*, where *B_ij_* is the BgRMS and *w_ij_* is either the stimulation strength *P_ij_* or the log MEP amplitude ln *M_ij_*. Because these two predictors were correlated (*r* = 0.42, *p <* 0.001), each reported model contains only one of them. For each outcome, *w* was selected by the Bayesian information criterion (BIC) under maximum likelihood [23]. For the latency, likelihood-ratio tests under maximum likelihood also asked whether each predictor improved the fit when it was added as a fixed effect to the model with the other. We call the selected latency model LME A and the selected amplitude model LME B; both were then calibrated by restricted maximum likelihood. We report the marginal and conditional coefficients of determination, 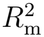 and 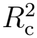 [24]. The figures show partial effects, that is, the population prediction with the other predictor held at its sample mean, together with the partial residuals. Tests were two-sided at *α* = 0.05. All analyses were performed in MATLAB R2025b (The MathWorks, MA, USA), with the models calibrated by its functions `fitglme` and `fitlme`.

### 3. Results

### 3.1. Occurrence of the MEP echo

The relaxation screen accepted 2,468 of the 3,973 trials, and the number of accepted trials varied widely between subjects, from 3 to 219 (Appendix D). An MEP was detected in 1,845 of the accepted trials (74.8%), and an MEP echo followed the MEP in 435 of these (23.6%; Table 1). Echoes occurred in 21 of the 22 subjects, and Fig. 1B shows an example.

### 3.2. Occurrence against stimulation strength and pre-stimulus EMG

The echo rate depended strongly on stimulation strength (Fig. 2A). It was 14.3% at 25–35 %MSO, rose to 29.5% and 30.1% at 35–55 %MSO and fell to 16.6% at 65–70 %MSO. The lowest strength with an echo was 26 %MSO; at or below 25 %MSO, few trials carried an MEP and none carried a verified echo. The strength GLMM confirmed this inverted U (Table 2). The strength terms improved the model (*χ*^2^(2) = 73.8, *p <* 0.001), as did the quadratic term alone (*χ*^2^(1) = 71.4, *p <* 0.001), and the fitted rate peaked at 48.5 %MSO.

**Table 2:**
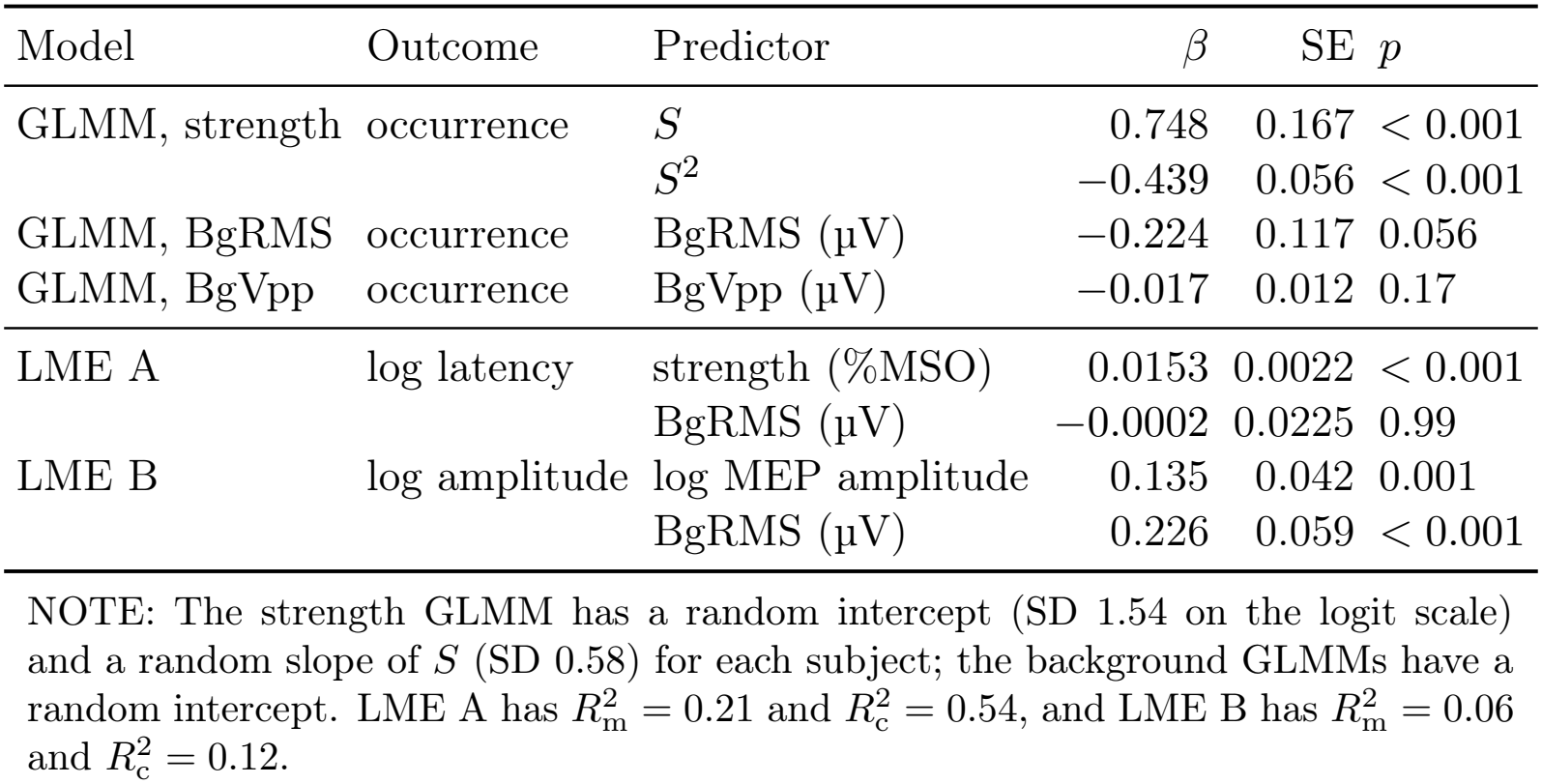
Fixed effects of the mixed-effects models. The GLMMs (binomial generalised linear mixed-effects models) were fitted on the analysis set (1,845 trials, 22 subjects), and the LMEs (linear mixed-effects models) on the echo set (435 trials, 21 subjects). *S* is the stimulation strength, centred at 40 %MSO and scaled per 10 %MSO. Intercepts are not shown.

| Model | Outcome | Predictor | *β* | SE | *p* |
|---|---|---|---|---|---|
| GLMM, strength | occurrence | *S* | 0.748 | 0.167 | < 0.001 |
|  |  | *S*<sup>2</sup> | −0.439 | 0.056 | < 0.001 |
| GLMM, BgRMS | occurrence | BgRMS (µV) | −0.224 | 0.117 | 0.056 |
| GLMM, BgVpp | occurrence | BgVpp (µV) | −0.017 | 0.012 | 0.17 |
| LME A | log latency | strength (%MSO) | 0.0153 | 0.0022 | < 0.001 |
|  |  | BgRMS (µV) | −0.0002 | 0.0225 | 0.99 |
| LME B | log amplitude | log MEP amplitude | 0.135 | 0.042 | 0.001 |
|  |  | BgRMS (µV) | 0.226 | 0.059 | < 0.001 |

NOTE: The strength GLMM has a random intercept (SD 1.54 on the logit scale) and a random slope of *S* (SD 0.58) for each subject; the background GLMMs have a random intercept. LME A has *R*<sub>m</sub><sup>2</sup> = 0.21 and *R*<sub>c</sub><sup>2</sup> = 0.54, and LME B has *R*<sub>m</sub><sup>2</sup> = 0.06 and *R*<sub>c</sub><sup>2</sup> = 0.12.

**Figure 2.**
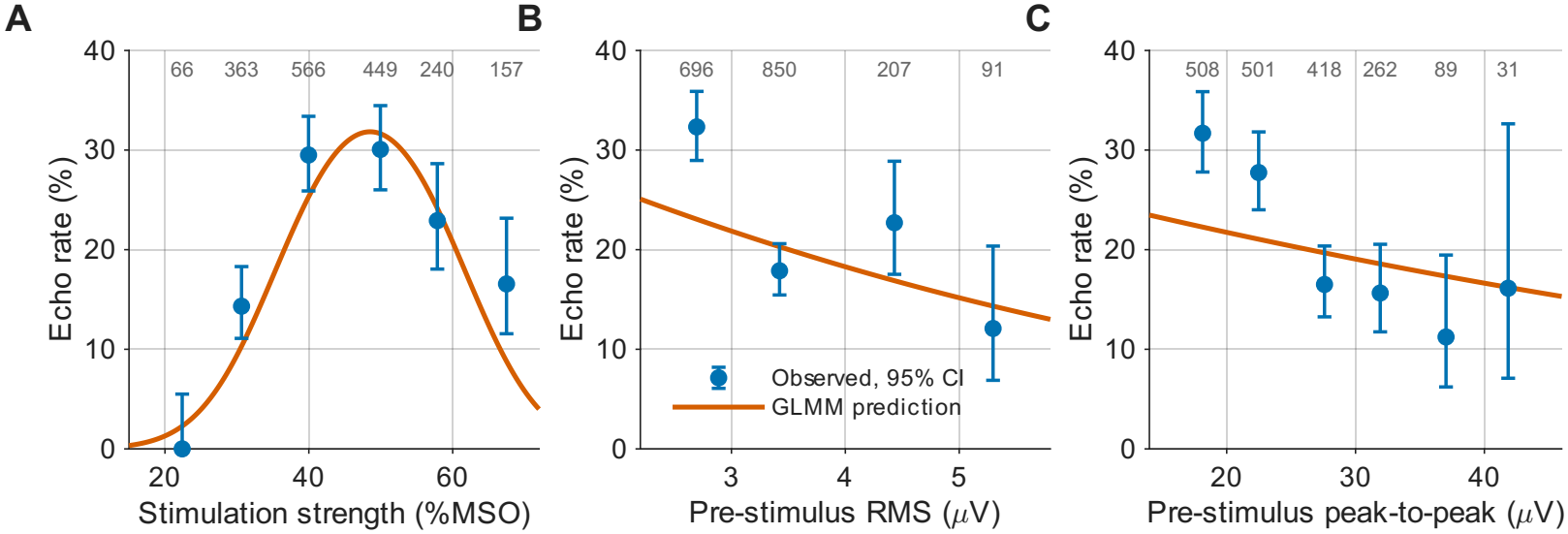
Occurrence of the MEP echo in the 1,845 trials with an MEP, against stimulation strength (A, bins of 10 %MSO), pre-stimulus RMS (B, 1 µV) and pre-stimulus peak-to-peak amplitude (C, 5 µV). Circles, placed at the mean predictor value of each bin, show the observed rate and its 95% Wilson confidence interval; the numbers at the top give the trials per bin, and bins with fewer than 30 trials are omitted. Lines show the population prediction of each GLMM (Table 2), with all random effects set to zero. Because the observed rates also include differences between subjects, which the models assign to the random effects, the lines need not pass through the circles.

Pre-stimulus EMG was not significantly associated with the occurrence of an echo (Fig. 2B and C). The echo rate was 32.3% for a BgRMS of 2–3 µV, 17.9% for 3–4 µV, 22.7% for 4–5 µV and 12.1% for 5–6 µV. It was 31.7% for a BgVpp of 15–20 µV and between 11.2% and 16.5% in each 5 µV bin from 25 to 45 µV. Neither BgRMS (*p* = 0.056) nor BgVpp (*p* = 0.17) reached significance, and both estimates were negative (Table 2).

### 3.3. Onset latency

The echo had a median onset latency of 218.8 ms (interquartile range [IQR] 70.2 ms; range 61.3–488.2 ms). Stimulation strength predicted the latency better than MEP amplitude did (ΔBIC = *−*124.2). Adding strength to the model with MEP amplitude improved the fit greatly (*χ*^2^(1) = 108.6, *p <* 0.001), whereas adding MEP amplitude to the model with strength improved it only slightly (*χ*^2^(1) = 6.4, *p* = 0.011). The latency increased by 1.5% per 1 %MSO (*p <* 0.001; Table 2), and the fitted latency rose from 171 ms at 26 %MSO to 335 ms at 70 %MSO (Fig. 3A). BgRMS had no significant effect (*p* = 0.99), and the fixed effects explained 21% of the variance (Table 2). Because the MEP onset (standard deviation [SD] 1.5 ms) and the MEP offset (SD 19.6 ms) varied much less than the echo onset (SD 71.5 ms), the intervals from either mark to the echo onset restate the echo latency (Appendix C).

**Figure 3.**
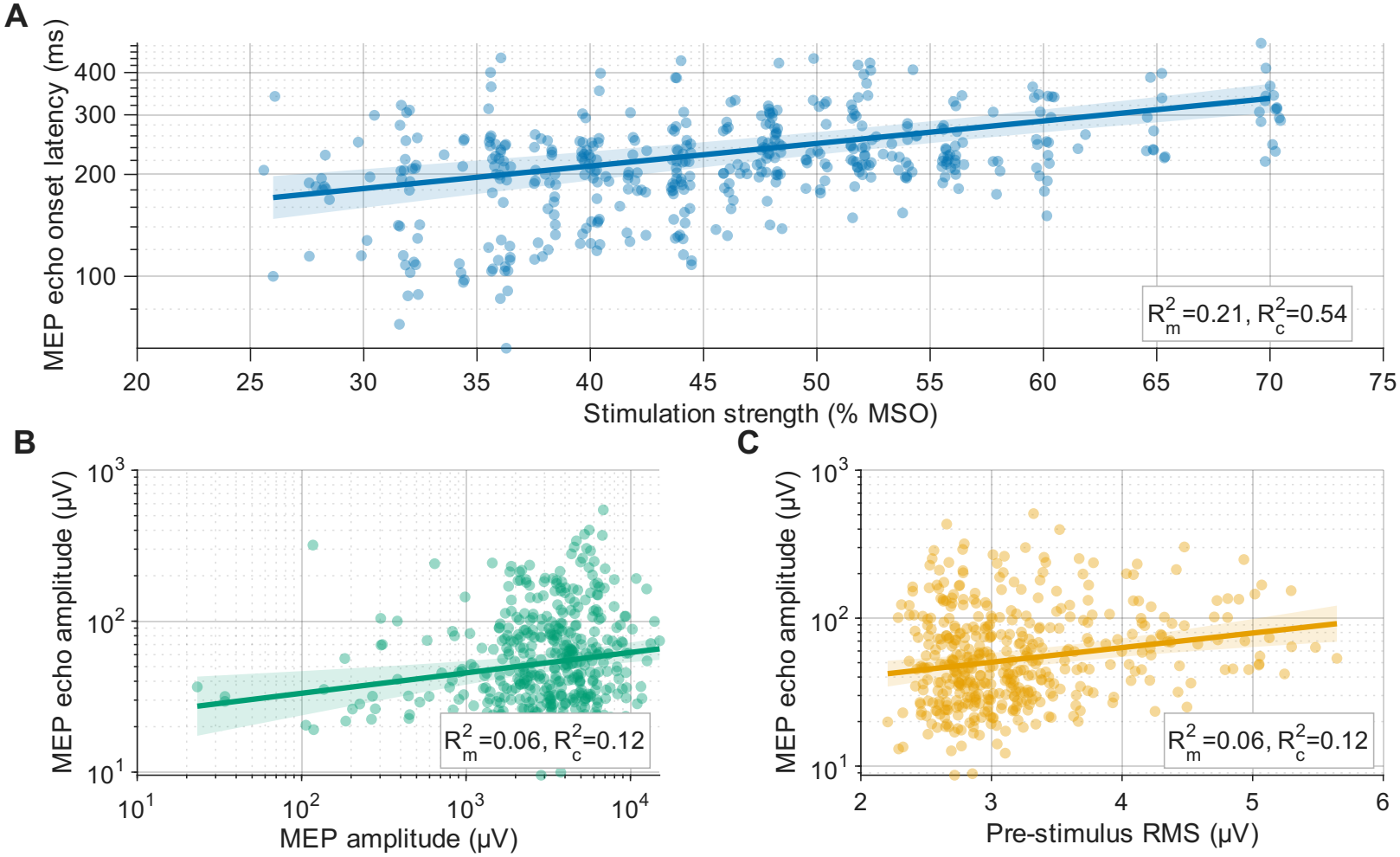
Partial effects of the two linear mixed-effects models on the echo set (435 trials, 21 subjects). Each panel shows the population prediction (line), its 95% confidence band (shaded) and the partial residuals (dots). (A) Onset latency against stimulation strength (LME A). (B, C) Echo amplitude against MEP amplitude and pre-stimulus RMS (LME B); both panels show one model, so their *R*^2^ values are equal.

### 3.4. Amplitude

The echo amplitudes were right-skewed, with a median of 48.9 µV (IQR 58.7 µV; Fig. 4A), far below the median MEP amplitude of the same trials (3,498 µV). Every echo exceeded the background amplitude span of its own trial, defined as the range between the 2.5th and 97.5th percentiles of the filtered EMG in the last 100 ms before the pulse (Fig. 4B). The ratio of echo amplitude to span had a median of 6.3 (IQR 3.9–11.7) and a minimum of 1.19.

**Figure 4.**
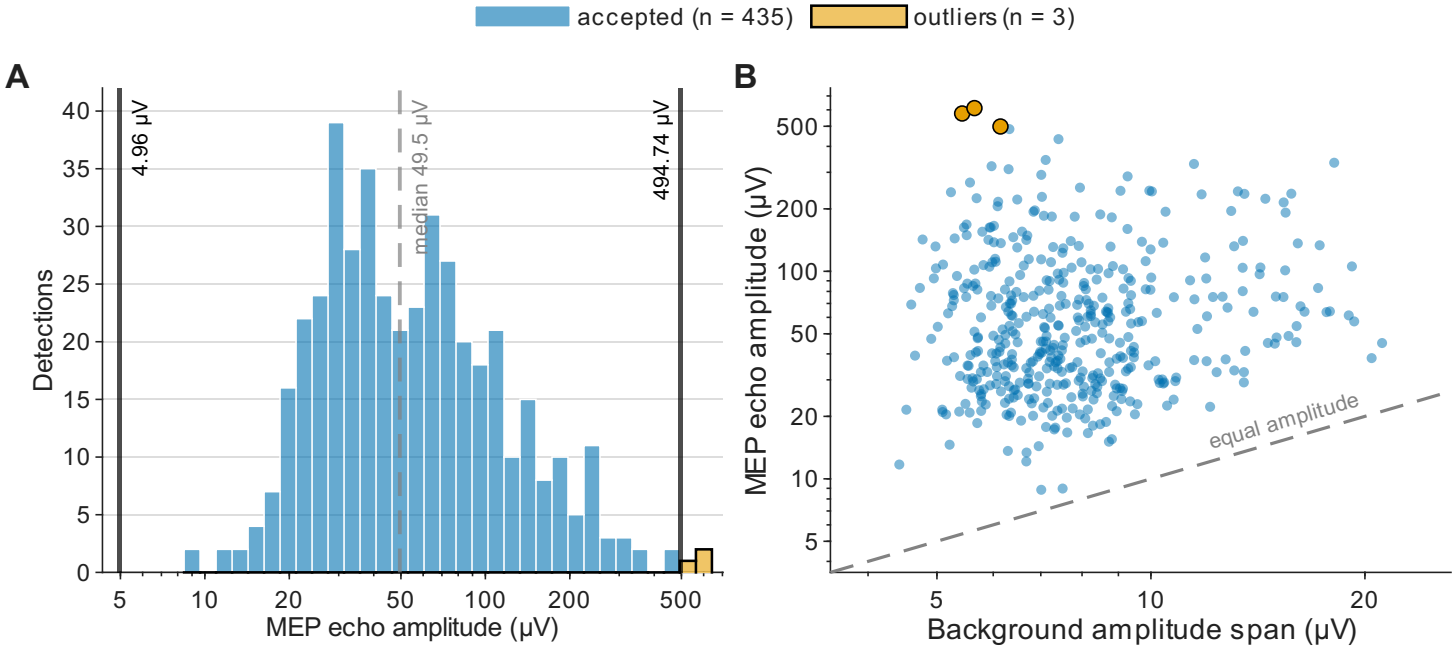
Amplitudes of the 438 echo detections that passed the visual inspection. Each count in A and each point in B is one trial. Blue marks the echo set and orange the amplitude outliers. (A) Distribution on a logarithmic axis with bins of equal ratio. The solid lines mark the two outlier thresholds and the dashed line the median. (B) Echo amplitude against the background amplitude span of the same trial, on logarithmic axes. The dashed line marks equal amplitude.

For the echo amplitude, the BIC preferred MEP amplitude to stimulation strength (ΔBIC = *−*7.1). The echo amplitude increased by approximately 10% per doubling of the MEP amplitude (*p* = 0.001) and by 25% per 1 µV of BgRMS (*p <* 0.001; Fig. 3B–C). Both effects were small, and the fixed effects explained only 6% of the variance (Table 2).

### 3.5. Waveform shape

The MEPs shared a common waveform, whereas the echoes, each aligned on its detected onset, had no dominant common waveform (Fig. 5). The first principal component explained 42.0% of the MEP shape variance but only 17.5% of the echo shape variance, and the first five components explained 87.6% and 50.6%, respectively. The mean waveform held 52.0% of the energy of the normalised MEP segments but only 1.8% of the echo segments. The contrast did not arise from the larger MEP set, because a PCA of the MEPs of the echo set gave a first component of 51.1%. The first two MEP components closely resembled the first and second time derivatives of the mean MEP (|*r*| = 0.98 and 0.92) and therefore describe the onset jitter of a single waveform. The echo was also closer to the noise than the MEP. Its window RMS was a median of 3.1 times the pre-stimulus RMS, against 167 times for the MEP.

**Figure 5.**
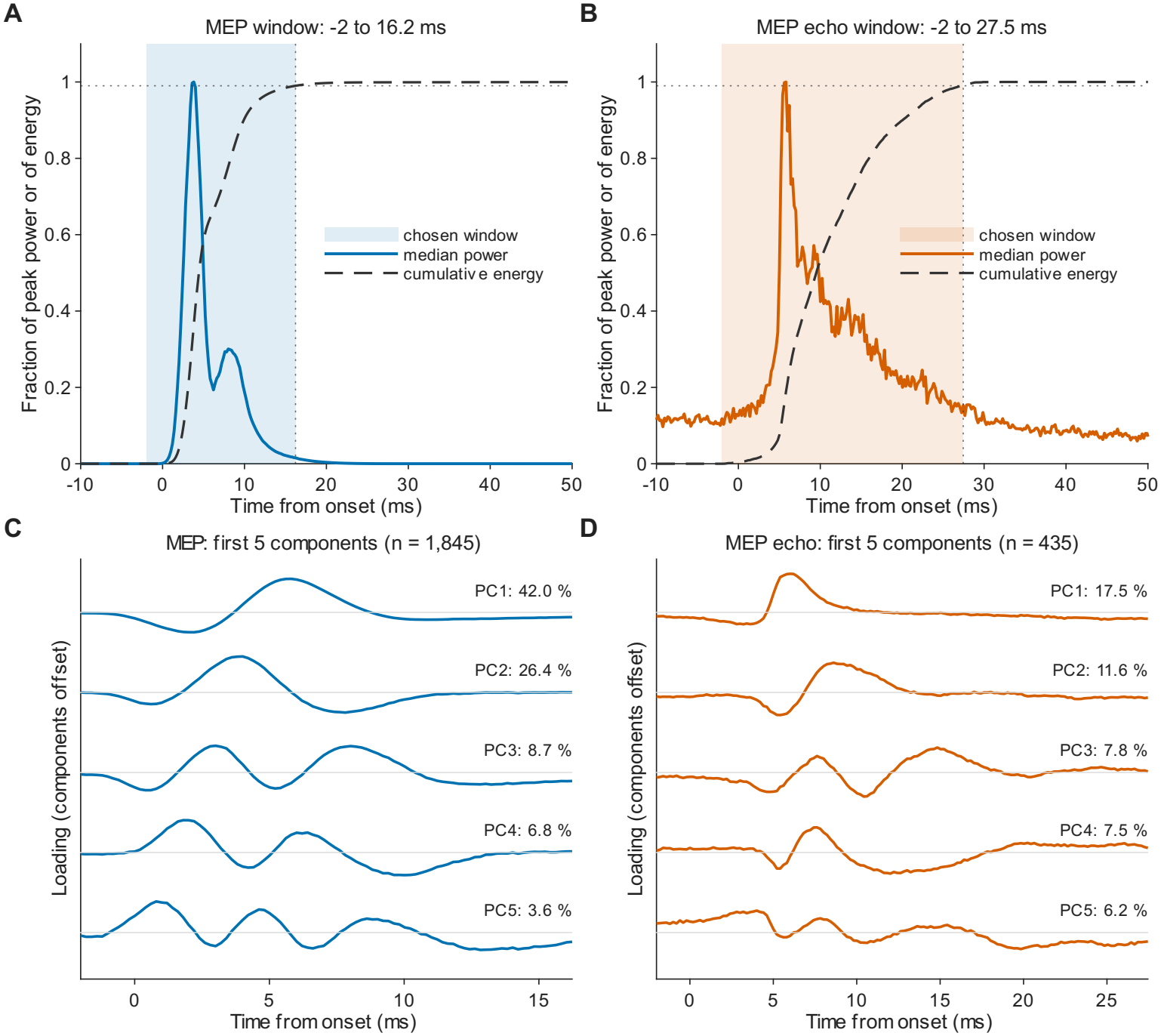
Shape PCA of the MEP (1,845 trials) and of the MEP echo (435 trials), each aligned on its own detected onset. (A, B) The analysis window (shaded) runs from 2 ms before the onset to 99% of the cumulative energy (dashed) of the median power profile (solid). (C, D) The first five principal components, offset vertically, with the share of the shape variance that each explains.

## 4. Discussion

A late EMG response, here named MEP echo, followed the MEP in approximately one quarter of the trials with an MEP and occurred in 21 of 22 subjects. Its fitted onset latency increased with stimulation strength from 171 ms to 335 ms, and its occurrence followed an inverted U against strength but was not significantly associated with pre-stimulus EMG. Its amplitude was small and depended only weakly on MEP amplitude and pre-stimulus EMG, and the echoes shared no dominant common waveform.

### 4.1. The echo is a response to the stimulus

Four observations argue against residual voluntary activity as the source of the echo. (a) Every trial passed a strict relaxation screen before and after the pulse. (b) Pre-stimulus EMG was not significantly associated with echo occurrence, and the estimate was negative. (c) The echo latency increased systematically with stimulation strength. (d) After the visual inspection, EMG responses were rare in trials without an MEP (8 of 623, 1.3%), against 435 of 1,845 trials with an MEP (23.6%) (Appendix B). This comparison is not matched for strength; however, most trials without an MEP had low TMS strengths, at which echoes were also rare in trials with an MEP. Together, these observations suggest that the echo depends on the MEP or on the cortical activation that produces it.

The positive effect of BgRMS on echo amplitude does not contradict this conclusion. Voluntary background activity increases corticospinal excitability and MEP size [25–27], and the motor threshold of FDI is lower during contraction than at rest [28]. A similar gain can scale the echo amplitude once it occurs. Part of the effect can also arise from the measurement. The detection threshold scales with the background EMG of each trial, so a higher background (even without muscle pre-innervation) lets only larger echoes pass and adds noise to their amplitude [29].

### 4.2. Relation to the cortical silent period

The echo latency lies mostly within the range of silent-period durations in contracting muscle [5, 6, 9], and both increase with stimulation strength [4–6, 30, 31]. The later part of the silent period is of cortical origin [32– 34] and is thought to be mediated by GABA_B_ receptors [35]. In humans, a GABA_B_ agonist increases the TMS-evoked N100 potential of the electroencephalogram [36]. In the contracting FDI, an EMG burst follows the silent period [10] and can also interrupt it [37]. After a conditioning pulse, cortical excitability in relaxed FDI increases transiently at 190–210 ms, and with a stronger conditioning pulse the onset of this late cortical disinhibition and the silent-period duration increase together [38].

We propose that the echo is the relaxed-muscle counterpart of the burst that follows the silent period. When the inhibition decays, a transient excess of excitation can drive a few corticospinal neurons or motoneurons above threshold. In relaxed FDI, however, another paired-pulse study found no net facilitation after long-interval inhibition, even with a conditioning pulse at 160% of the resting motor threshold [39], which agrees with an echo that reaches threshold in only a minority of trials. The irregular waveform agrees with an asynchronous discharge of a few motor units rather than with the synchronous volley of the MEP.

This model can explain the rise of the echo rate with strength, because a stronger pulse causes a larger MEP and a stronger inhibition. The decline above approximately 50 %MSO is harder to explain. A longer and deeper inhibition might leave a weaker post-inhibitory excitation. The method can also contribute. The echo search ends at 500 ms and the fitted latency reaches 335 ms at 70 %MSO, so late echoes at high strengths can fall outside the search; a late echo that extends beyond 550 ms also causes the relaxation screen to reject its trial. Our data cannot separate these possibilities.

The echo latency was better explained by stimulation strength than by MEP amplitude, which agrees with a mechanism that depends on the cortical stimulus more than on the size of the peripheral response. The silent period behaves similarly. Its duration increases with stimulation strength, but one study found no relation to MEP size [4] and another found a correlation across subjects at a fixed stimulation strength [40].

### 4.3. Limitations

The subjects were young, healthy and right-handed, and we recorded one muscle with one coil orientation and biphasic pulses. Other muscles, pulse forms and populations can behave differently. Because stimulation strength is given in %MSO rather than relative to the individual motor threshold, part of the inverted U can reflect differences in threshold between subjects, and the random slope of the GLMM absorbs only part of these differences. The echo rate also depends on the detection threshold and on the visual verification, which relied on the judgement of the investigators. Surface EMG does not resolve single motor units, and intramuscular recordings are needed to test whether the echo consists of a few units. We furthermore did not test the contribution of the acoustic coil click, for example with noise masking or a sham coil [41, 42]. Because the recordings of the parent dataset with muscle pre-innervation belong to a separate analysis, we also did not compare the echo with the silent period in the same subjects.

## 5. Conclusions

The MEP echo appears to be a frequent late EMG response of relaxed hand muscle after single-pulse TMS. Its latency increases with stimulation strength within the range of the cortical silent period, its occurrence follows an inverted U against strength, and its waveform is irregular. In contrast to expectations, pre-stimulus EMG was not significantly associated with its occurrence. These properties are consistent with a release from post-stimulus inhibition.

## Authorship contribution statement

**Ke Ma:** Data curation, Formal analysis, Software, Visualization, Writing – original draft. **Siwei Liu:** Formal analysis, Software. **Charalambous C. Charalambous:** Conceptualization, Writing – review & editing. **Sabrina Lorenz:** Investigation. **Lukas Hadinger:** Investigation. **Lisa-Maria Scherleitner:** Investigation. **Thomas Kammer:** Methodology, Resources, Supervision, Validation, Writing – review & editing. **Stephan M. Goetz:** Conceptualization, Supervision, Validation, Writing – review & editing.

## Declaration of competing interest

None of the authors has relevant conflicts of interest to disclose.

## Appendix A. Detection algorithm

Let *s*_pre_(*t*) and *s*_post_(*t*) be the raw pre-stimulus and post-stimulus blocks, Δ*t* the sampling interval, *w* the number of samples in 10 ms, *W_t_* the *w*-sample window centred at *t*, and *τ_c_* = 10 ms the minimum duration of a crossing. The filtered signal is *x*(*t*) = *H*_LP_*{s*(*t*)*}*, with *H*_LP_ the 600 Hz low-pass filter.

*MEP*. The envelope is the moving standard deviation

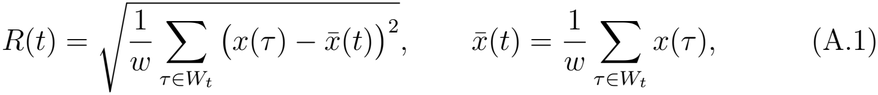

and the threshold is *θ*_MEP_ = *P*_99_(*R*_pre_). The onset and offset are

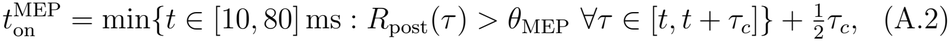

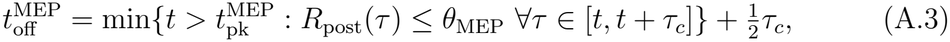

where 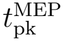 is the envelope peak and the offset search ends at 400 ms. The added half window reports the middle sample of the qualifying run. Because a centred window lets the envelope rise up to *w/*2 samples before the signal, this constant shift cancels that lead.

*MEP echo*. The envelope is the moving average of the absolute derivative,

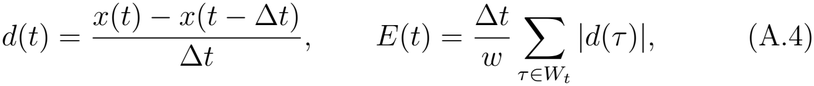

with the threshold *θ*_echo_ = *P*_99_(*E*_pre_). Differentiation removes a constant offset exactly. The onset and offset are

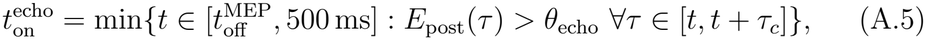

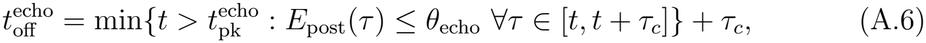

where 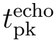 is the first local maximum of *E*_post_ after the onset. These marks take the outer sample of their run, so that the window does not close inside a later spike of the echo. The window 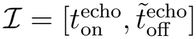 is clamped to a duration of 10–100 ms,

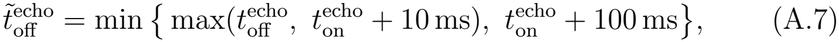

and the echo amplitude and onset latency are

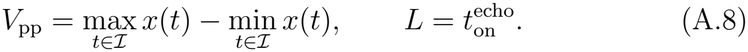

## Appendix B. Responses without an MEP

The echo search requires an MEP. As a check, we ran the same detector on the 623 accepted trials without an MEP, with the search opened 50 ms after the pulse, and inspected its detections visually, blinded to stimulation strength. An EMG response passed this inspection in 8 trials (1.3%), namely 3 of 234 trials at 5 %MSO and 5 of 389 trials at 14–36 %MSO, whereas 438 of the 1,845 trials with an MEP (23.7%) carried a detection that passed the visual inspection. We regard the rare responses without an MEP as unwanted muscle activity.

## Appendix C. Timing intervals between the MEP and the echo

Two intervals follow from the event times of each trial of the echo set, 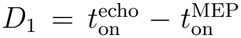 and 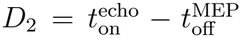, where *D*_2_ is the silent interval between the end of the MEP and the start of the echo. Table C.1 gives the distributions, and Fig. C.1 shows every pair.

Because the MEP onset varies little, *D*_1_ is the echo onset displaced by a nearly constant value (Spearman *ρ* = 1.000 between *D*_1_ and the echo onset). The MEP offset varies more, but its variance is 7.5% of that of the echo onset, so *D*_2_ retains almost all the variation of the echo onset (*ρ* = 0.939). Both intervals lengthen with stimulation strength. In linear mixed-effects models with a random intercept and slope for each subject, the slopes were 3.41 ms per %MSO for *D*_1_ (SE 0.47), 2.61 for *D*_2_ (SE 0.53) and 3.36 for the echo onset (SE 0.47; all *p <* 0.001). The slope of *D*_2_ is smaller because the MEP offset also lengthens with stimulation strength (*ρ* = 0.401). The MEP duration likewise increases with stimulation strength, at rest and during contraction [43].

**Figure C.1.**
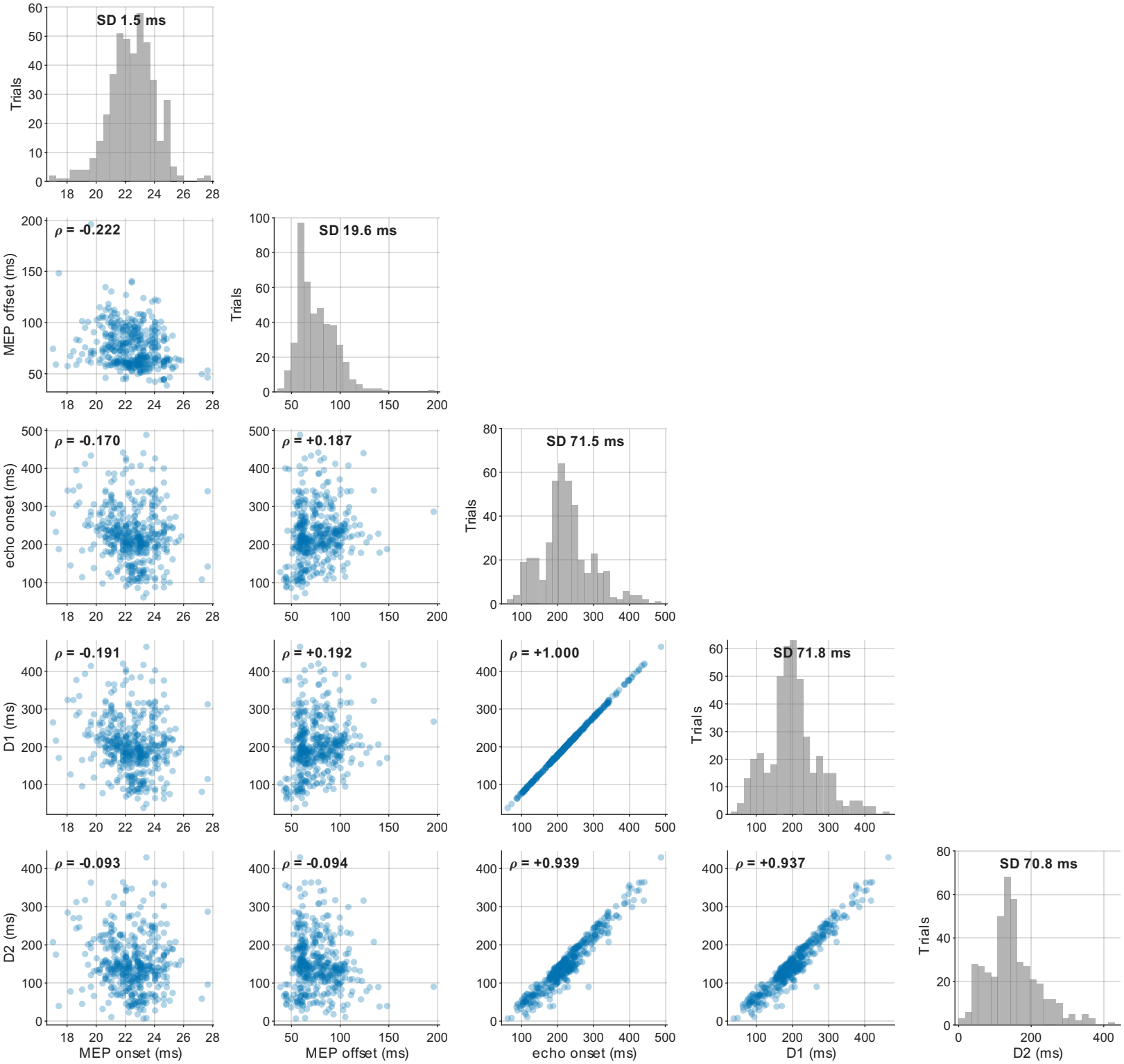
Pairwise relations among the three event times and the two intervals over the echo set. The diagonal shows the distribution of each quantity with its standard deviation; each panel of the lower triangle shows one pair with Spearman’s *ρ*. Each axis is scaled to the range of its own variable.

**Table C.1:** Demographics, trial counts and MEP-echo statistics for each subject. The four count columns are the four trial sets of Table 1. IQR, interquartile range.

| Quantity | Median | IQR | Minimum | Maximum | SD |
|---|---|---|---|---|---|
| MEP onset | 22.4 | 2.0 | 17.0 | 27.7 | 1.5 |
| MEP offset | 72.3 | 27.8 | 38.5 | 196.2 | 19.6 |
| Echo onset | 218.8 | 70.2 | 61.3 | 488.2 | 71.5 |
| *D*<sub>1</sub> (MEP onset to echo onset) | 197.0 | 69.6 | 38.1 | 464.7 | 71.8 |
| *D*<sub>2</sub> (MEP offset to echo onset) | 141.1 | 83.2 | 6.8 | 429.5 | 70.8 |

## Appendix D. Per-subject summary

**Table D.1:** Event times and intervals over the echo set (435 trials). All values in ms. SD, standard deviation.

| Subject | Sex | Age<br>(yr) | Height<br>(cm) | Recorded<br>trials | Accepted<br>trials | MEP<br>detected | Echo<br>detected | Echo onset (ms)<br>median (IQR) | Echo *V*<sub>pp</sub> (µV)<br>median (IQR) |
|---|---|---|---|---|---|---|---|---|---|
| 003 | M | 22 | 188 | 231 | 219 | 170 | 86 | 194.4 (81.8) | 45.0 (52.9) |
| 004 | M | 23 | 168 | 221 | 55 | 36 | 20 | 221.9 (119.6) | 94.1 (64.2) |
| 005 | F | 21 | 164 | 230 | 218 | 168 | 13 | 220.8 (32.2) | 34.5 (16.2) |
| 006 | F | 22 | 163 | 240 | 156 | 122 | 13 | 309.8 (67.2) | 43.2 (125.8) |
| 007 | F | 23 | 165 | 120 | 85 | 56 | 26 | 199.0 (87.4) | 75.2 (119.4) |
| 008 | M | 24 | 180 | 110 | 110 | 77 | 1 | 205.8 (0.0) | 18.0 (0.0) |
| 009 | F | 21 | 160 | 230 | 85 | 63 | 18 | 256.2 (93.0) | 85.1 (64.3) |
| 011 | F | 23 | 163 | 240 | 65 | 27 | 9 | 210.8 (49.8) | 90.5 (91.7) |
| 014 | M | 25 | 184 | 240 | 119 | 99 | 10 | 253.9 (16.8) | 51.6 (52.0) |
| 016 | F | 19 | 180 | 120 | 6 | 4 | 2 | 242.0 (40.7) | 150.4 (172.5) |
| 017 | F | 25 | 170 | 240 | 176 | 129 | 15 | 263.9 (46.7) | 31.5 (41.6) |
| 018 | F | 22 | 173 | 120 | 3 | 1 | 1 | 488.2 (0.0) | 34.1 (0.0) |
| 020 | M | 23 | 193 | 120 | 116 | 88 | 14 | 243.2 (96.8) | 41.9 (36.5) |
| 021 | M | 23 | 179 | 240 | 75 | 60 | 33 | 210.2 (31.3) | 57.5 (46.9) |
| 022 | F | 22 | 163 | 120 | 79 | 63 | 35 | 229.7 (40.7) | 75.2 (101.0) |
| 023 | F | 22 | 170 | 120 | 94 | 81 | 0 | — | — |
| 024 | M | 21 | 184 | 230 | 164 | 115 | 64 | 187.3 (107.1) | 46.6 (76.4) |
| 025 | F | 27 | 163 | 230 | 186 | 140 | 14 | 248.5 (127.9) | 28.5 (28.7) |
| 026 | M | 22 | 190 | 111 | 108 | 79 | 30 | 251.8 (103.6) | 44.2 (39.4) |
| 027 | M | 21 | 194 | 120 | 72 | 60 | 23 | 272.9 (78.2) | 45.1 (36.0) |
| 028 | F | 22 | 165 | 110 | 108 | 91 | 2 | 192.1 (107.6) | 28.4 (8.3) |
| 029 | M | 21 | 183 | 230 | 169 | 116 | 6 | 291.8 (56.1) | 55.1 (33.5) |
| Total |  |  |  | 3,973 | 2,468 | 1,845 | 435 | 218.8 (70.2) | 48.9 (58.7) |

M, male; F, female. Subjects 008 and 018 have one echo each, so their IQR is zero; subject 023 had no echo (—). The last row is pooled over the echo set.

## Notes

### Competing Interest Statement

The authors have declared no competing interest.

